# The pulmonary venous pressure gradient in experimental ARDS and sepsis: association with lung edema, tachycardia and autonomic dysfunction

**DOI:** 10.64898/2026.12.20.775562

**Authors:** Mattia Busana, Carlo Chiumiento, Lorenzo Giosa, Lea Klein, Simon Schauder, Peter Herrmann, Simone Gattarello, Onnen Moerer

## Abstract

**Background:** Pulmonary edema is a common finding in critically-ill patients, and the distinction between Acute Respiratory Distress Syndrome (ARDS) and hydrostatic edema is a cornerstone of pathophysiology. However, pulmonary artery occlusion pressure (PAOP) approximates true pulmonary capillary pressure (Pcap) only in a healthy lung, and a post-capillary venoconstriction can raise Pcap independently of PAOP. We explored the interplay between the dysregulation of autonomic nervous system and Pcap and its association with pulmonary edema during experimental ARDS and sepsis.

**Methods:** Secondary analysis of two porcine study protocols, including 49 pigs (ARDS n=9, sepsis n=22, control n=18). ARDS was induced with oleic or hydrochloric acid and sepsis with lipopolysaccharide; control animals were only instrumented. All animals were mechanically ventilated and studied at baseline, at injury, and every 3 to 4 hours for 24 hours. Additional twelve pigs were euthanized before any ventilation, to provide a reference value for normal lung weight. Pcap was measured with the Holloway technique, where its value is extrapolated using the dynamics of the pulmonary pressure decay during occlusion. Pulmonary venous pressure gradient was defined as PVG=Pcap−PAOP. We also measured Heart Rate Variability (HRV) in time and frequency domains and end-experimental lung weight.

**Results:** ARDS and sepsis increased PVG from ∼10 to 18 mmHg. PVG dose (area under the PVG–time curve) was associated with normalized lung weight (r=0.46, p=0.001) and with loss of respiratory system compliance (r=−0.63, p<0.001). These associations overlapped with those of the fluid balance, which was related to the PVG dose (r=0.73). Control animals also developed pulmonary edema compared with non-ventilated pigs (9.5±2.2 vs 6.6±0.7 g/kg, p=0.034). HRV was markedly reduced. Heart rate (HR) was the strongest correlate of PVG (+0.58 mmHg per 10 beats/min): after adjustment for HR, only low-frequency power remained inversely associated with PVG. Only half of the HR effect was accounted for by oxygenation and PaCO₂.

**Conclusions:** Pcap rose independently of PAOP, and PVG was associated, together with the fluid balance, with lung edema. Autonomic dysfunction was associated with a higher PVG. These hypothesis-generating findings suggest that the possible autonomic modulation of pulmonary edema deserves further investigation.

## Background

Pulmonary edema is a very common finding in critically ill patients, resulting in impaired gas exchange and deteriorating lung mechanics [1]. The leakage of fluid from the capillaries into the interstitial space increases the overall lung weight. According to the “sponge model“, this increased weight, under the influence of gravity, causes compression atelectasis in the dependent lung zones, thereby diminishing the alveolar surface available for effective ventilation [2, 3]. Historically, the movement of fluid across the capillaries has been explained by the Starling forces [4, 5], from which it follows that the factors affecting the development of edema are the hydrostatic pressure, capillary permeability, the oncotic pressure gradient between plasma and interstitium. In the Intensive Care Unit (ICU) it is a common belief that, while during ARDS capillary permeability is severely altered, hydrostatic pulmonary edema only arises following primary cardiac dysfunction. This somewhat fictional division has been already established in 1994 with the American-European Consensus Conference [6]: ARDS should be called as such only with a Pulmonary Artery Occlusion Pressure (PAOP) < 18 mmHg. In other words, in ARDS the hydrostatic component is considered of minor importance.

However, it has long been known that PAOP approximates the real pulmonary capillary pressure (Pcap) only in a healthy lung [7]. In the presence of a strong post-capillary venoconstriction, for example, the difference between Pcap and PAOP increases and PAOP becomes a poor proxy of Pcap, which is, however, the true driver of capillary filtration. In High-Altitude Pulmonary Edema (HAPE), for example, the hypoxic vasoconstriction at the venous level raises Pcap without affecting PAOP [8].

Over time, our group has conducted numerous animal studies focused on Ventilator-Induced Lung Injury (VILI), ARDS, and sepsis [9–13]. While focusing on the mechanical determinants of pulmonary edema has yielded some notable findings, a more general explanation for fluid extravasation in our experimental setting has been lacking. Notably, even control animals and animals ventilated at very low intensity developed some degree of pulmonary edema [10].

A common feature observed in our experiments is a significant sympathetic activation following the sudden onset of a life-threatening condition, be it ARDS, sepsis or following the initiation of injurious mechanical ventilation. Interestingly, the detailed role of the Autonomic Nervous System (ANS) and its derangements in the ICU have not been extensively studied, although it may have significant effects on various aspects of critical illness. In other contexts, however, the interplay between ANS and pulmonary hemodynamics is well described. Flick and coworkers [14], already in 1975, reported the case of a patient suffering from respiratory failure secondary to sepsis in which the pulmonary edema affected only one lung, contralateral to an older sympathectomy. Secondly, the neurogenic pulmonary edema following an abrupt rise in intracranial pressure is a well-established entity [15]. Lastly, Juratsch et al., in 1980 [16] showed how the sympathetic innervation of the pulmonary artery is key in producing pulmonary hypertension and, more recently, Shao-Liang and colleagues [17] brought promising clinical data on the pulmonary artery denervation as a potential treatment for chronic pulmonary hypertension. Thus, there is good reason to suspect that, in conditions of severe autonomic derangement such as critical illness, the ANS may play an important role in modulating pulmonary vascular pressures. In this study, we therefore assessed the discrepancy between Pcap and PAOP, and its association with lung edema, in experimental ARDS and sepsis. Our guiding hypothesis was that autonomic dysfunction is linked to the rise in Pcap, not only as an epiphenomenon but as a modulating factor. If confirmed, this would justify mechanistic studies on how the ANS modulates the pulmonary circulation in ARDS and sepsis.

## Methods

### Study subjects

A total of 49 female pigs (56 ± 7 kg) were included in this work from two study protocols that were approved by the local ethical committee. Nine animals (group “ARDS”) were included from a larger study already published [13] where ARDS was induced either with oleic acid (OA, n = 3) or with hydrochloric acid (HCl, n = 6). Twenty-two animals (group “Sepsis”) were also included from a study where sepsis was induced with lipopolysaccharide (LPS, manuscript in preparation). Finally, 18 animals were only instrumented but did not receive any injurious substance and were used as controls (group “Control”, manuscript in preparation). The complete inclusion and exclusion counts for each group are detailed in the study-flow diagram in **Figure S1**. All these animals were intubated, mechanically ventilated, and instrumented with a central venous catheter, a pulmonary artery catheter, a PiCCO catheter and esophageal manometry. All experiments were conducted in prone position. An additional twelve pigs, whose organs were required for other experimental purposes, were euthanized directly after induction of anesthesia, before any injury or ventilation, to provide a reference value for normal lung weight. The details of the animal preparation can be found in the **Supplemental Digital Content.**

### Measurements

In each experiment, we measured blood gases, partitioned respiratory mechanics and advanced hemodynamics at baseline. After that, the animals underwent the induction of ARDS or sepsis, and a measurement named “Injury” was taken when the pre-determined criteria were reached (between 1 and 3 hours, depending on the experiment). After that, we studied the animals every 3 (Control and Sepsis) or 4 hours (ARDS) for a total of 24 hours. A complete set of measurements was repeated at each timepoint. The two protocols had slightly different sampling schedules. For the analysis, ARDS measurements were assigned to the nearest timepoint of the other protocol; the measurement taken 1 h after injury is shown as a separate timepoint (3 h, ARDS only) and was excluded from the statistical models.

#### Pulmonary capillary pressure

The tracings of the pulmonary arterial pressure were acquired at 120 Hz and analyzed offline. The moment of the occlusion was also recorded. Pulmonary capillary pressure (Pcap) can be measured from the profile of the pulmonary pressure decay following the occlusion of the pulmonary artery, as described by Holloway [18]. Briefly, the moment of occlusion was identified with few milliseconds of uncertainty(T0). An exponential fitting is performed on the pressure waveform between 0.3 and 2s after the occlusion. Pcap is then identified after interpolating backwards at T0 (**Figure 1**). The pulmonary venous pressure gradient (PVG) was calculated as Pcap - PAOP. No expiratory hold was performed during signal acquisition; the occlusions were therefore performed during ongoing tidal ventilation. The PVG dose was defined as the area under the PVG–time curve over the 24 h of the experiment (mmHg × h), computed for each animal with the trapezoidal rule, i.e., assuming a linear time course between consecutive measurements.

**Figure 1:**
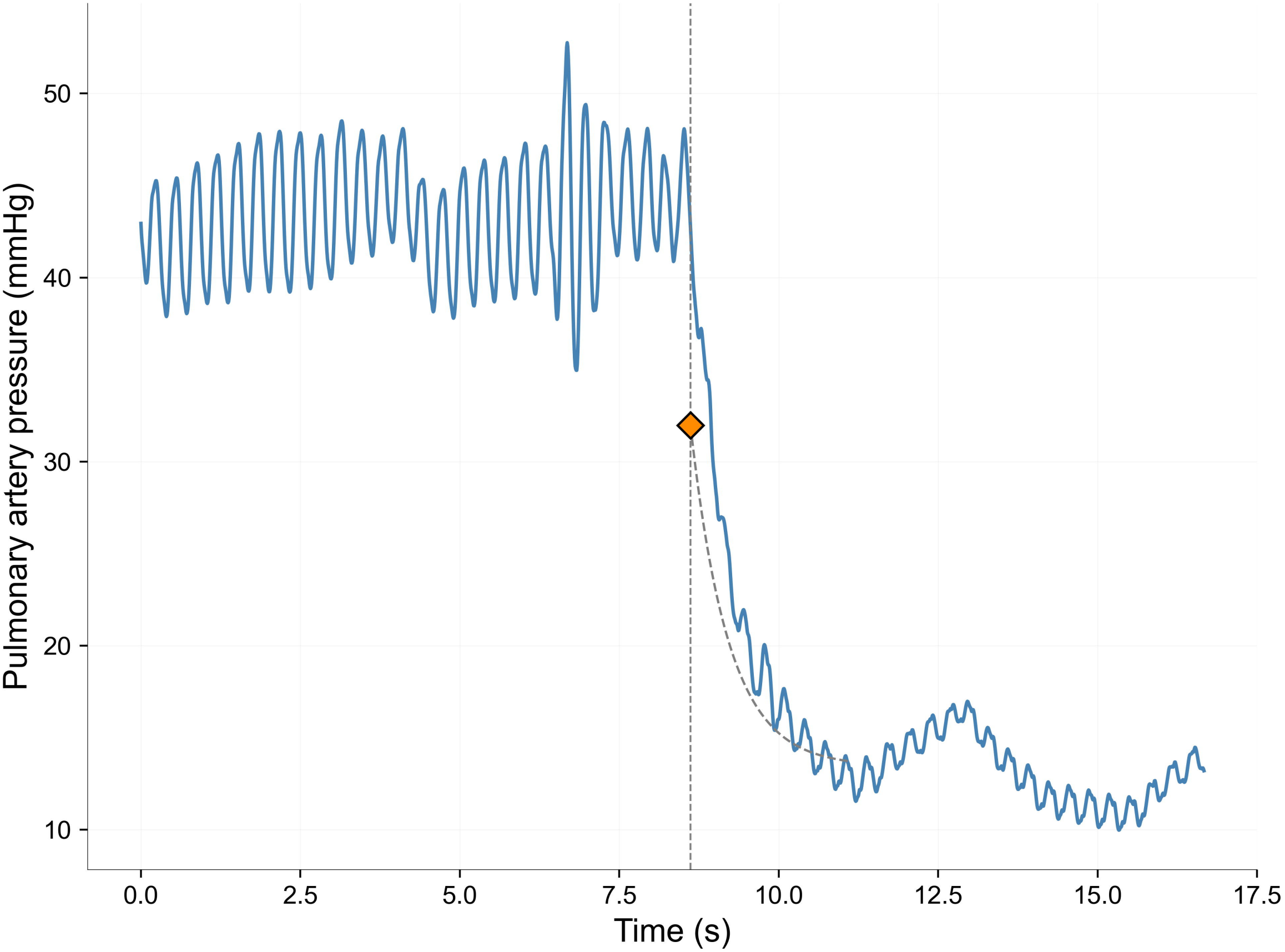
Example of a pulmonary artery pressure tracing during a transient occlusion. The waveform shows a decrease from the diastolic value to PAOP. Pcap is extrapolated back to the moment of the occlusion using the dynamics of the pressure decay, as described in the main manuscript.

We also partitioned the pulmonary vascular resistance into its pre- and post-capillary components:

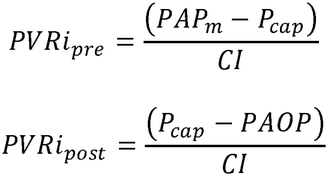

where PVR_ipre_ and PVR_ipost_ are the pre- and post-capillary resistances indexed to body surface area (BSA), PAPm is the mean pulmonary arterial pressure and CI is the cardiac index.

#### Heart Rate Variability

Arterial pressure waveforms were recorded continuously. R-R intervals (i.e.,pulse-to-pulse intervals from the arterial pressure waveform) were extracted using a validated peak-detection algorithm from the Biomedical Toolkit of LabView (National Instruments, Texas, USA). From the raw traces, stationary, artifact-free segments of 5 minutes were selected for analysis, in accordance with short-term Heart Rate Variability (HRV) standards [19, 20]. The tachograms were visually inspected and pre-processed: segments with ectopic beats were excluded entirely. In the time domain, we calculated, among the others, the Root Mean Square of Successive Differences, analyzed after natural log transformation (RMSSD_log_), which quantifies the beat-to-beat variability of consecutive R-R intervals and reflects short-term fluctuations in heart rate. It is considered a robust time-domain index of parasympathetic (vagal) modulation of the sinoatrial node. For frequency domain analysis, the sampled R-R series were processed via Fast Fourier Transformation (FFT). Power spectral density was integrated into the classical frequency bands: Very Low Frequency (VLF, 0.003–0.04 Hz), Low Frequency (LF, 0.04–0.15 Hz) and High Frequency (HF, 0.15–0.40 Hz); total power was calculated as the sum of the three bands. Finally, a non-linear assessment was performed using the Poincaré plot [21, 22], a geometrical representation of the RR_n_ interval plotted against the subsequent RR_n+1_ interval. We calculated the two standard descriptors derived from the plot geometry: SD1, representing the short-term variability and SD2, representing long-term variability. The SD1/SD2 ratio was also calculated.

### Statistical Analysis

Data are reported as mean ± standard deviation or median [interquartile range], as appropriate. The differences between groups at baseline and the end-experimental variables were tested using analysis of variance. Associations between per-animal variables were assessed with Pearson’s correlation. The time course of the variables was studied with a linear mixed-effects model, with the animal id as a random effect, time, experimental group and their interaction as fixed effects and the physiological variable of interest as the dependent variable. The association between heart rate and PVG was decomposed with a mediation analysis based on linear mixed-effects models with a random intercept per animal: for each candidate mediator, the models mediator ∼ heart rate and PVG ∼ heart rate + mediator were fitted, from which the indirect effect and the proportion mediated were derived. Mediators were tested first individually and then jointly; 95% confidence intervals were obtained from 1000 cluster-bootstrap replicates (resampling animals). Two tailed p<0.05 was considered statistically significant. All analyses were performed with Python and its libraries pandas, numpy, scipy and matplotlib. Only timepoints with complete measurements of pulmonary hemodynamics and HRV were included.

## Results

### Baseline

Overall, 294 observations were acquired from the 49 animals. In **Table 1** we present the physiological data in the three groups at baseline, as well as after the induction of ARDS or sepsis. As expected, respiratory mechanics and hemodynamics worsened in both conditions in a remarkably similar magnitude. At baseline, the three groups presented few differences which are worth mentioning: first the weight of the animals was around 20-25% larger in the ARDS group compared to sepsis and controls. Although the baseline oxygenation was normal in all three groups, it was slightly better in ARDS, which also showed a slightly elevated deadspace.

#### Time course of the pulmonary physiology

**Figure 2** shows the time course of oxygenation (PaO_2_/FiO_2_, **panel A**) and lung mechanics (respiratory system compliance, **Figure 2, panel B and Figure S2**). The nadir of the PaO_2_/FiO_2_ was strongly associated with the nadir of the compliance (p < 0.001, R^2^= 0.68, **Figure S3**). The two variables, overall, tended to improve over time. **Figure 2**, **panel C**, shows the time course of the PVG: it increased markedly with the presence of the damage and, while it decreased in the ARDS group (where the lung damage was caused only at the beginning of the experiment), it remained altered and elevated in the Sepsis group (where the LPS was continuously administered throughout the experiment, **Figure S4**). **Figure S5** displays the partition of pulmonary vascular resistance. The post-capillary component (PVR_ipost_) was proportionally slightly higher at baseline, as previously described [23] and remained so throughout. After an initial rise at injury, both components tended to normalize over time.

**Figure 2:**
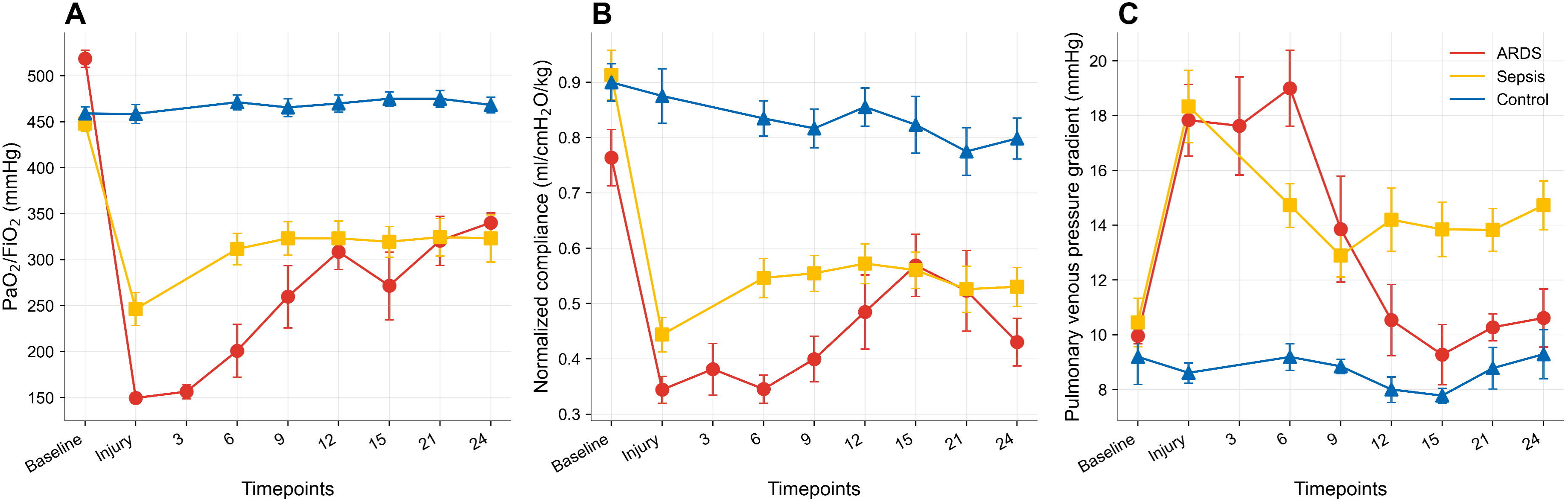
• Panel A: Time course of PaO2/FiO2 ratio in ARDS (red), Sepsis (yellow), and Control (blue) groups. Main effects over groups, time and interaction p<0.001. • Panel B: Time course of normalized respiratory system compliance. Main effects over groups, time and interaction p<0.001. • Panel C: Time course of PVG. Main effects over groups, time and interaction p<0.001.

#### End experimental variables

In **Figure 3**, **panel A**, we show the normalized lung weight at the autopsy. The ARDS group displayed the highest value, followed by the Sepsis and the Controls. As a comparison, in the plot we also show the lung weight of the healthy animals that never underwent any mechanical ventilation and were sacrificed just after the anesthesia induction. The Controls had a significantly elevated lung weight despite the absence of any experimentally induced lung damage.

**Figure 3:**
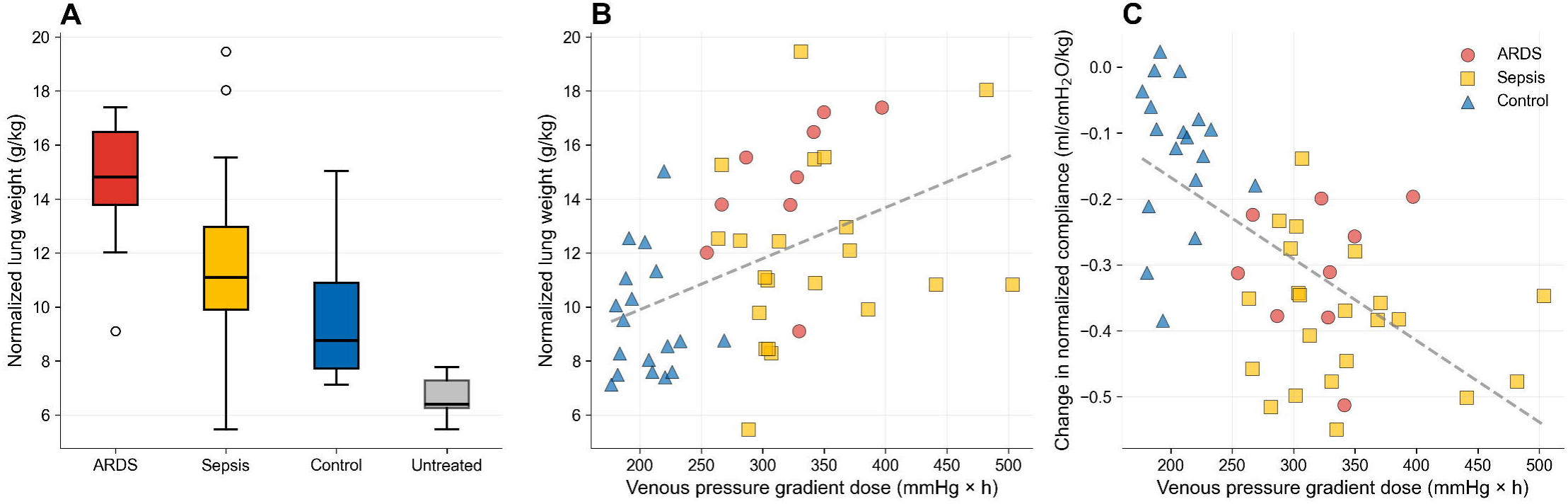
• Panel A: normalized lung weight across groups, including untreated healthy controls (grey boxes). One-way ANOVA p < 0.001; Tukey’s post-hoc test. Post-hoc analysis: ARDS vs Control: p<0.001; ARDS vs Untreated: p<0.001; Sepsis vs Control: p=0.029; Sepsis vs Untreated: p<0.001; Control vs Untreated: p=0.034 • Panel B: PVG dose vs normalized lung weight. Pearson’s r = 0.46 (95% CI 0.20 to 0.66), p = 0.001. • Panel C: PVG dose vs change in normalized respiratory system compliance from Baseline to 24 h. Pearson’s r = −0.63 (95% CI −0.78 to −0.43), p < 0.001.

**Figure 3** also illustrates the correlation between the PVG dose and two outcomes: the normalized lung weight (**panel B**) and the relative change in normalized respiratory system compliance (final vs. initial) (**panel C**). Both plots show a significant relationship between the PVG dose and measures of pulmonary edema. The cumulative fluid balance was increased in both ARDS and sepsis (**Figure S6**), was closely related to the PVG dose (r = 0.73, p < 0.001), and was itself significantly associated to lung weight and of the change in compliance. When both variables were entered in the same model, they explained 28% of the variance in lung weight and 51% of the change in compliance. For lung weight, the estimate of the PVG dose fell from 1.89 to 0.70 g/kg per 100 mmHg·h (95% CI −0.86 to 2.25), and that of the fluid balance from 2.06 to 1.56 g/kg per 100 ml/kg (95% CI 0.07 to 3.06). For the change in compliance, the fluid balance remained associated (−0.091 ml/cmH₂O/kg per 100 ml/kg, 95% CI −0.147 to −0.035), whereas the PVG dose was attenuated (−0.053 per 100 mmHg·h, 95% CI −0.112 to 0.007). Finally, among the animals above the median for the fluid balance, an exposure to a PVG of 12–18 mmHg sustained for several hours remained associated with a higher lung weight (**Figure 4, panel B**).

**Figure 4:**
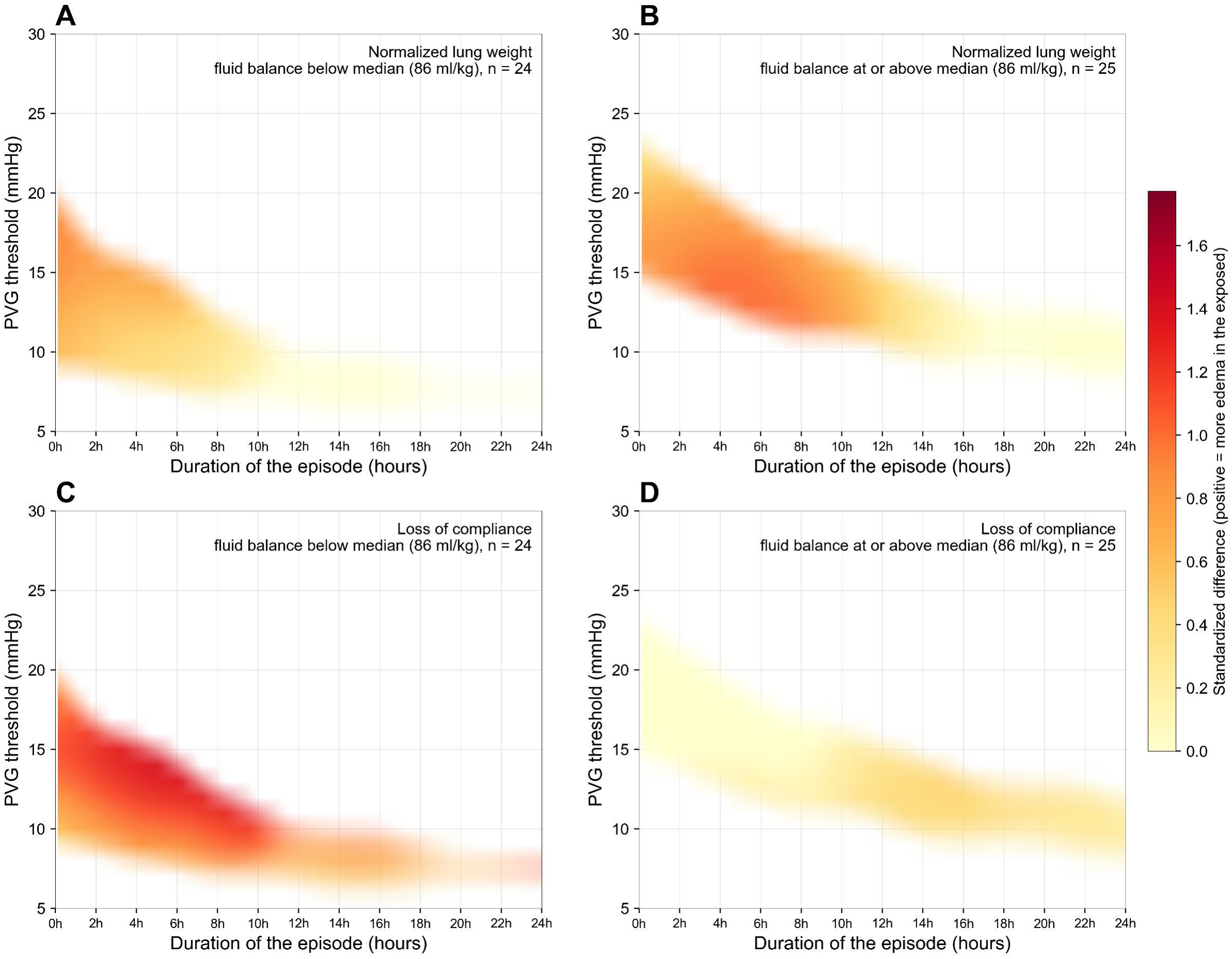
Intensity and duration of the exposure to the PVG and lung edema at 24 h in the animals with a cumulative fluid balance below (panels A and C; n = 24: 18 Control, 3 ARDS, 3 Sepsis) and at or above (panels B and D; n = 25: 6 ARDS, 19 Sepsis) the median of 86 ml/kg. For each threshold (y axis) and duration (x axis), an animal was classified as exposed if it had at least one timepoint with PVG at or above the threshold lasting at least that duration, on the PVG–time curve used for the PVG dose. Within each subgroup, the color is Cohen’s d of the outcome between exposed and non-exposed animals, with positive values indicating more edema in the exposed.

#### The autonomic nervous system

The heart rate (HR, **Figure 5**, **panel A**) rose dramatically with the administration of the injurious substance and remained constantly elevated throughout the experiment, despite a trend towards normalization. In the remaining panels, we show measurements of HRV in the time domain (RMSSD_log_, **panel B**), and summary variables of the Poincaré plot (SD1/SD2 ratio, **panel C**). **Panel D** shows that the total spectral power of HRV was reduced during critical illness. Moreover, especially in ARDS and, to a lesser extent, in sepsis, there was a proportional reduction in the spectral power of the high frequencies (**panel E**) and a specular increase in the low frequencies (**panel F**). These plots show a substantial reduction in the parasympathetic component of the ANS and/or a sympathetic overdrive, an alteration that occurred with the onset of critical illness and persisted throughout the experiment. **Figure 6** displays the relationship between RMSSDlog and the PVG. A fitted reverse Hill function showed an increase in the PVG associated with a reduction of HRV, especially pronounced below a RMSSD_log_ of 2. As most HRV indices are mathematically coupled with HR itself, as shown by Sacha [24], we further assessed how HR affected the relationship between HRV and PVG. After the adjustment for HR, the time-domain and high-frequency indices were no longer associated with PVG, whereas the absolute LF (and VLF) power remained inversely associated with it. We therefore performed a mediation analysis to decompose the association between HR and PVG. As shown in **Figure 7** and **Table S1**, every 10 beats/min increase in HR was associated with a 0.58 mmHg increase in PVG; roughly half of this effect was not mediated, whereas the other half was mediated by impaired oxygenation (PaO_2_/FiO_2_) and hypercapnia (PaCO_2_).

**Figure 5:**
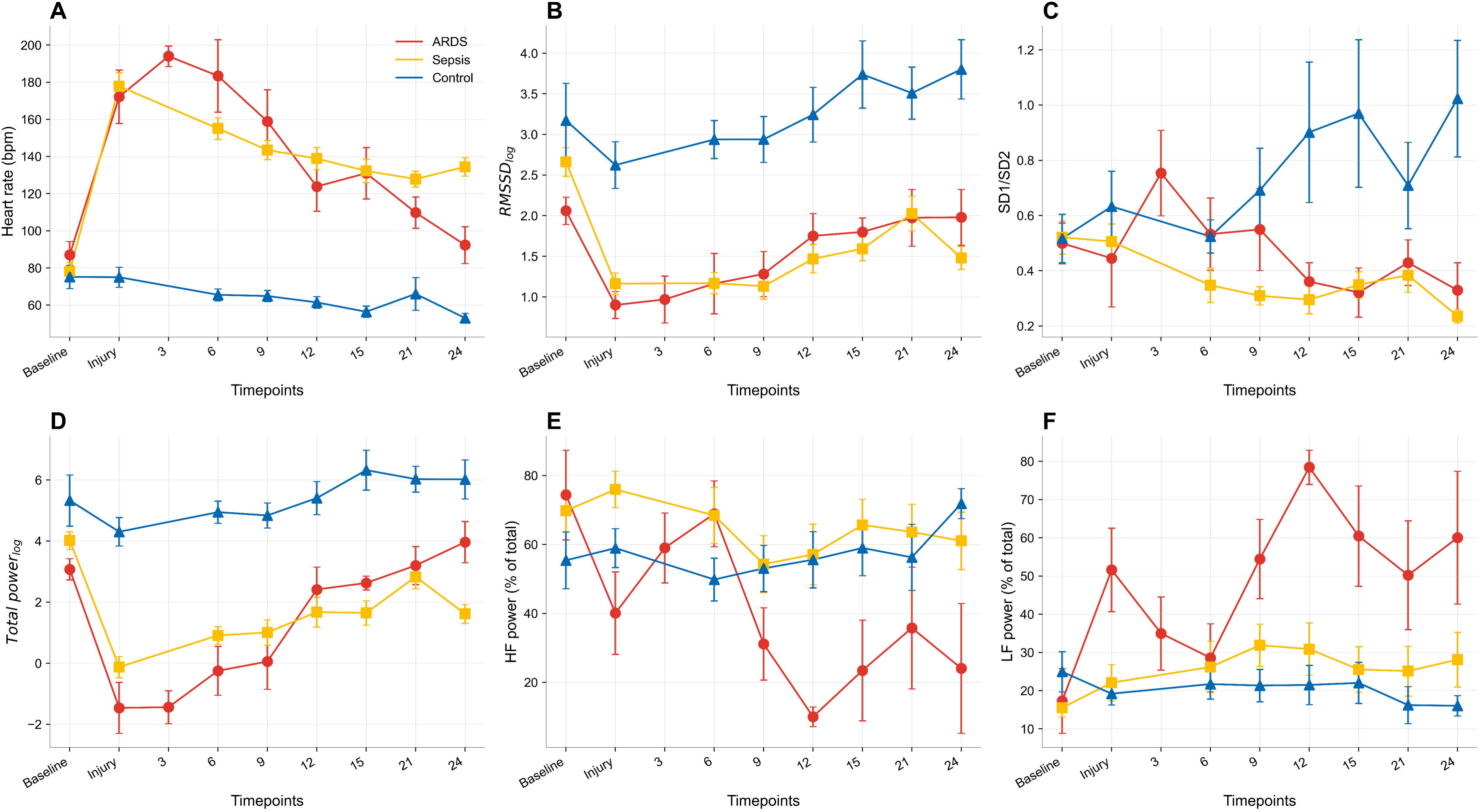
Time course of heart rate and HRV-related variables in ARDS (red circles), Sepsis (yellow squares) and Control (blue triangles) groups. • Panel A: Heart rate. Main effects over groups p < 0.001, time and interaction p < 0.001. • Panel B: Natural log of the root mean square of successive differences of the pulse intervals (RMSSDlog). Main effects over groups and time p < 0.001, interaction p = 0.023 • Panel C: Ratio of short-term to long-term variability of the Poincaré plot (SD1/SD2). Main effects over groups p = 0.006, time p = 0.658, interaction p < 0.001. • Panel D: Natural log of the total spectral power (sum of the very-low-frequency, low-frequency and high-frequency bands, 0.003–0.40 Hz; fast Fourier transform, ms²). Main effects over groups p < 0.001, time and interaction p < 0.001. • Panel E: High-frequency power as a percentage of the total spectral power. Main effects over groups p = 0.022, time p = 0.126, interaction p = 0.003. • Panel F: Low-frequency power as a percentage of the total spectral power. Main effects over groups p < 0.001, time p = 0.095, interaction p = 0.003.

**Figure 6:**
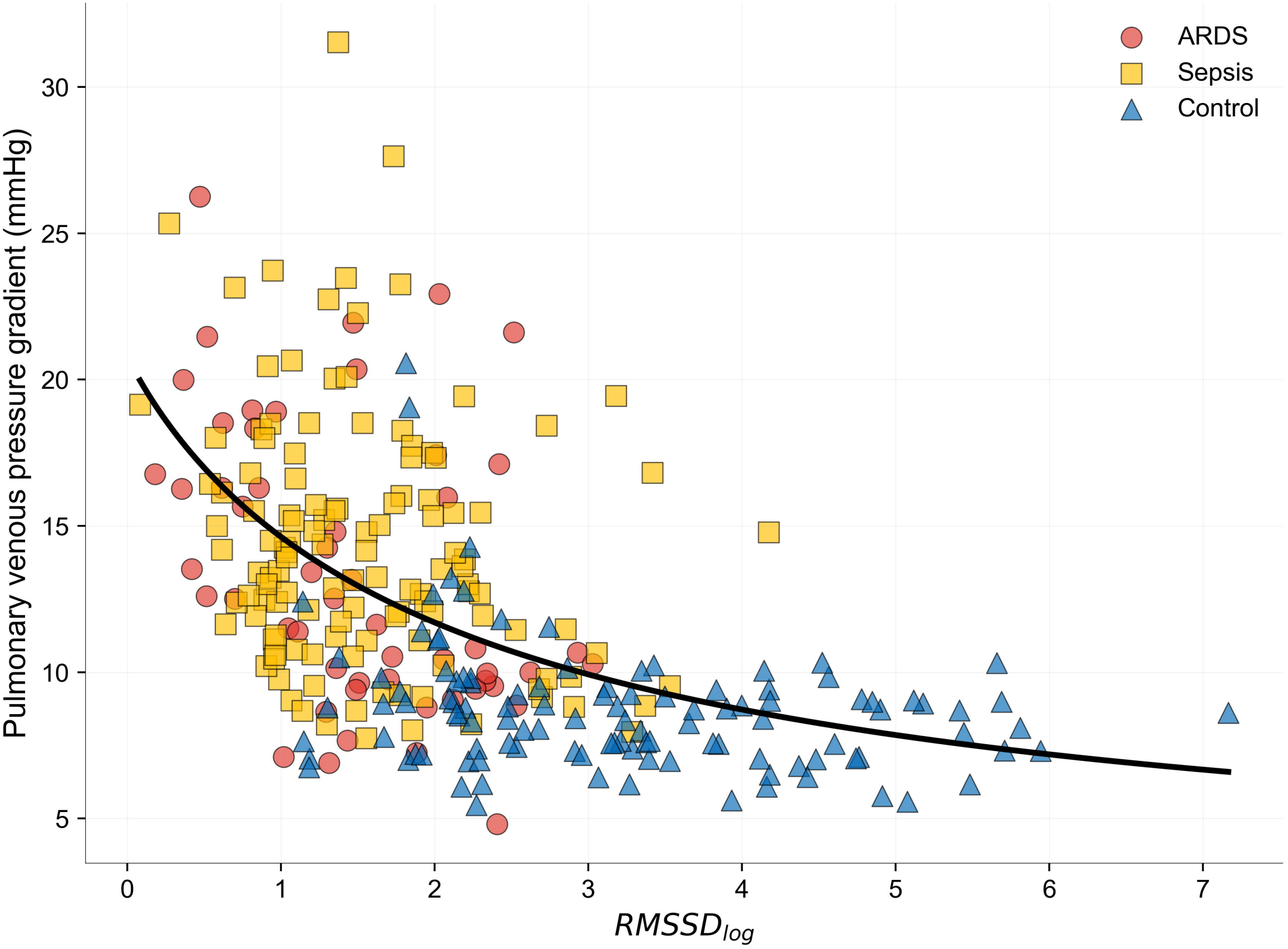
Relationship between RMSSD_log_ (x axis) and PVG (y axis). The solid line is a Hill function fitted to the pooled data. It fitted the data better than a simple linear regression (ΔAIC = 10.7). To account for the repeated measurements in each animal, we fitted two mixed-effects models with a random intercept per animal. The linear mixed model confirmed an inverse relationship, and the nonlinear mixed-effects Hill model fitted the data better than the linear mixed model. Its parameters were estimated with wide uncertainty and do not define an inflection point. None of these models separates the association within animals from that between animals.

**Figure 7:**
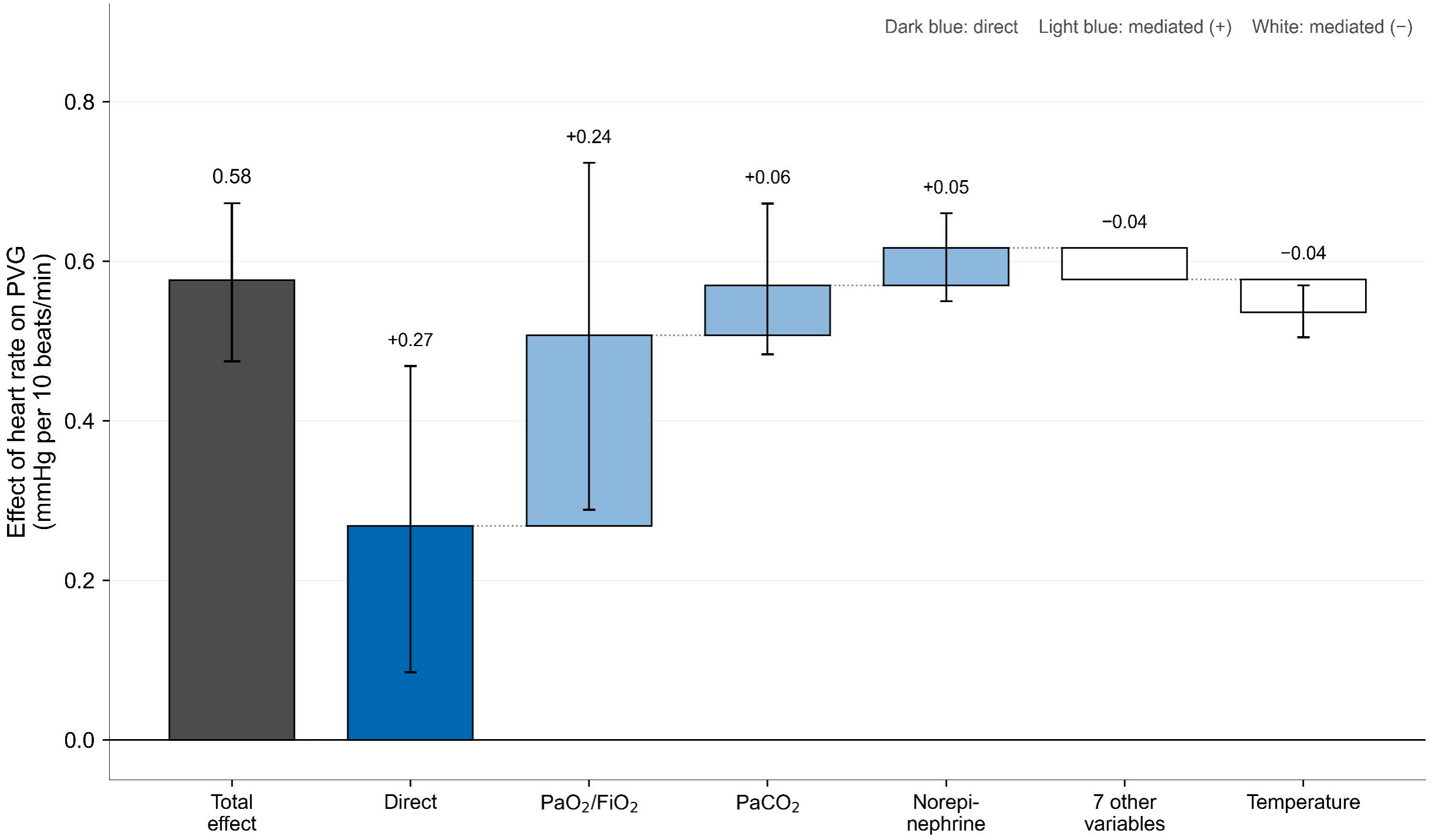
Decomposition of the association between HR and the PVG into a direct part and parts accounted for by physiological variables (mediation analysis). The first bar (dark grey) is the total effect: PVG was 0.58 mmHg higher for every 10 beats/min of higher HR. The following bars show how this effect splits when 11 physiological variables are entered together in the same model, drawn as a cascade in which each bar starts where the previous one ends. The direct part accounts for half of the effect, and the 11 variables for the other half, almost entirely through gas exchange. Whiskers are 95% CI from 1000 cluster-bootstrap replicates, and all estimates are from linear mixed-effects models with a random intercept per animal.

## Discussion

The findings of this work can be summarized as follows:

1. The experimental induction of ARDS and sepsis led to a rapid increase in Pcap and PVG.
2. The PVG dose to which the animals were exposed during the experiment was associated, together with the fluid balance, with lung edema and worsening of lung mechanics.
3. In these models, autonomic dysfunction (sympathetic overdrive and/or parasympathetic suppression), and tachycardia in particular, was associated with an increased PVG.

### The hydrostatic component of pulmonary edema

ARDS and cardiogenic pulmonary edema have been formally distinguished as separate conditions since 1994 [6]. While cardiogenic pulmonary edema is caused by increased hydrostatic pressure, ARDS results from elevated capillary permeability. Although the Berlin definition of ARDS [25] removed the strict 18 mmHg threshold for PAOP, the underlying principle persisted: in ARDS, the hydrostatic contribution to pulmonary edema is generally considered of minor importance, only becoming relevant in cases of pump failure or fluid overload. In the present study, however, Pcap rose substantially in both experimental ARDS and sepsis, and its absolute value could not be reliably estimated from PAOP, as the two measurements were related but with wide variability (**Figure S7**). Unfortunately, Pcap is not measured in routine clinical practice and cannot be obtained non-invasively. Furthermore, in critically ill patients, an elevated Pcap can occur alongside pump failure and fluid overload, which further complicates the clinical picture. The PVG dose, namely the continuous exposure of the lungs to an increased PVG over time, was associated with the development of pulmonary edema and worsening of the lung mechanics.It has been known for years that the time of exposure is a critical factor influencing the disruption of the alveolar-capillary membrane [26, 27]. Moreover, the increased-permeability framework still holds in hyperinflammatory conditions such as those studied here, as net filtration also depends on the permeability coefficient and on the interstitial oncotic pressure [28]. Whereas purely hydrostatic filtration washes out interstitial proteins and thereby limits edema, increased permeability raises the interstitial oncotic pressure, leaving lymphatic flow as the last safeguard against an accumulation of lung edema. Hence, in inflammatory conditions such as ARDS or sepsis, edema may form at a much lower hydrostatic pressure; the degree of this synergism is unknown but clinically relevant. Plasma oncotic pressure, the main force opposing filtration, was not measured in our animals; large volume resuscitation and capillary leak lower it, and thereby lower the capillary pressure at which edema develops [29].

We have previously shown that a positive fluid balance is one of the main drivers of pulmonary edema in mechanically ventilated animals [30]. Fluid loading and an increased PVG both raise the net filtration pressure, and the fall in plasma oncotic pressure that follows resuscitation may be one way in which they act together. In our animals, however, a higher PVG and a more positive fluid balance occurred together, and with this sample size their individual contributions to edema cannot be separated; whether the PVG adds to the effect of fluids could only be tested in a design in which the two vary independently. Nevertheless, as shown in **Figure 4**, among the animals with a fluid balance above the median, all of them injured, a PVG of 12–18 mmHg sustained for several hours was still associated with a higher lung weight. We must underline here that PVG is not meant to replace Pcap, which remains the pressure that drives filtration across the capillary wall. We used it in this study only to reduce the influence of PEEP (different across groups) on the pressure transmitted to the vessels. It is noteworthy that control animals also exhibited pathological pulmonary edema and deteriorated lung mechanics, as even gentle mechanical ventilation resulted in lungs that were not as healthy as those from animals sacrificed immediately without any experimental procedures (**Figure 3, panel A and Figure S8**). Several mechanisms may contribute, and general anesthesia, immobility and atelectrauma have all been proposed, including by our group [10]. The present study offers an additional possible explanation: the control group also exhibited a persistently elevated PVG. Although its absolute value may be overestimated because no expiratory hold was performed during the occlusions (**Table S2**), it remains well above the values reported in the literature: in mechanically ventilated patients without lung injury, the PVG is small and consistent, averaging around 2 mmHg [31], and it widens progressively with the severity of injury, reaching 6–8 mmHg in established ARDS [32]. These reference values should nevertheless be interpreted with caution, since the gradient also widens with increasing PEEP and depends on the curve-fitting method used to derive Pcap, which yields systematically different estimates [33]. These findings might indicate a predisposition to hydrostatic pulmonary edema, even in the absence of direct pulmonary injury.

### Autonomic dysregulation in critical illness

The analysis of the HRV in both the time and frequency domains serves as a valuable, non-invasive, although indirect, method for studying the ANS [19]. This approach has already found broad applicability across various medical domains, such as predicting outcomes in patients with chronic heart failure [34] and monitoring recovery after sports activities [35]. Briefly, the heart rate undergoes spontaneous fluctuations that are mediated by the continuous balance between the sympathetic and parasympathetic outflows on the sinoatrial node. The complete pharmacological ANS blockade abolishes these fluctuations, and the heart starts beating as regularly as an artificial pacemaker.

Overall, the measurements carried out in our animals show a potent reduction of the global HRV as measured both in time, as well as in the frequency domain. The Poincaré (**Figure 5, panel C**) plot also showed a reduction in the short-term variability as compared to the long-term variability. While the rapid fluctuations in HRV are primarily governed by parasympathetic output, the slower ones are potentially more closely linked to the sympathetic nervous system, although this latter relationship remains a heavily discussed and debated topic [36]. The fact that a sympathetic overdrive is indeed taking place is, in our opinion, out of question: if only a parasympathetic block was present, the heart rate would reach, at most, the intrinsic heart rate (i.e., the native rate of discharge of the sinus node without ANS interference), which is age and species specific, and in our case around 120 bpm [37]. A heart rate of almost 200 bpm, as we measured, clearly shows that the sympathetic nervous system plays itself a role.

The HRV analysis has been also performed in critically ill patients, and the findings are overall similar to what we have found in our animals [38, 39]: a strong reduction in the parasympathetic control and possibly an increase in the sympathetic drive. While the administration of catecholamines may represent an important confounder, we found no association between HRV variables and the Vasoactive Inotropic Score (VIS) (**Figure S9**), suggesting that large doses of adrenaline and noradrenaline may be a consequence of the hemodynamic derangement rather than the primary cause of the HRV alterations. The same may apply to sedation: **Figures S10 and S11** show that, despite a rather consistent sedation practice across all animals, sedation did not prevent a violent surge in sympathetic activity in response to the injurious stimuli. As general anesthesia is known to blunt sympathetic activation, such an autonomic surge is remarkable, particularly under the triple sedation regimen that we routinely use to comply with animal welfare regulations.

### Pcap and the autonomic dysregulation

Although the ANS plays a central role in cardiopulmonary regulation, its interaction with pulmonary hemodynamics has received limited attention in critically ill patients. Given the retrospective nature of our dataset, a causal relationship between HRV-derived indices and the increase in Pcap cannot be established. Other factors, such as local hypoxia and acidosis, may be the primary trigger, with ANS dysregulation acting as an epiphenomenon. Indeed, after adjustment for HR, most HRV-derived indices lost their statistical significance (except for LF power), and HR remained the strongest correlate of PVG. One could argue that disease severity alone explains this finding, but we believe the picture is less straightforward. Tachycardia is mostly regarded as a byproduct of critical illness to be tolerated or, at most, as a baroreflex response that may guide fluid administration; it is rarely considered a marker of a sympathetic activation with broader, whole-body effects, of which HR is simply the most readily observable sign. In our mediation analysis, only half of the association between HR and PVG was mediated by hypoxemia and/or hypercapnia, whereas the other half was not. Again, causality cannot be established.

Nevertheless, as described above, the contribution of the ANS to pulmonary hemodynamics is well described in other contexts, where it acts mostly as a potent modulator of local vascular responses [40, 41]. The present work is onlyhypothesis-generating: as critical illness is among the most life-threatening conditions, future experimental studies should test whether the ANS actively modulates pulmonary filtration pressures and could thus represent a monitoring and therapeutic target.

### Alternative mechanisms

Several non-neural mechanisms may also have contributed to our findings. LPS infusion, for example, can cause direct venoconstriction through the endothelin pathway [42]. Fang et al. proposed a Starling resistor mechanism, with venous compression rather than active vasoconstriction [43]. Causality may even be reversed: in isolated lungs, edema itself increases vascular resistance independently of vasomotor tone [44], and oleic acid injury raised microvascular pressure while leaving the venous segment unchanged [45]. Finally, microvascular thrombosis and occlusion are known features of ARDS, as shown by Vesconi et al. in 1988 [46] and recently re-emphasized during the COVID-19 pandemic [47, 48].

### Clinical implications

Results from animal studies under extreme conditions cannot be directly translated to human patients. However, some important points are worth mentioning. First, our results suggest that the hydrostatic component of edema seen without left ventricular dysfunction may arise downstream of the capillaries, with Pcap rising above PAOP.. Second, the profound ANS dysregulation that occurs under severe stress could be partly responsible for this phenomenon. While our experimental setup represents an extreme example, it is reasonable to hypothesize that the same may happen in many conditions during the ICU stay. Lastly, pulmonary venoconstriction and increased heart rate largely affect the right ventricular afterload and the ventricular-arterial coupling, which in turn might significantly impact the systemic hemodynamics.

### Limitations

This study has several limitations. Due to its retrospective design, the poor ECG quality forced us to rely on arterial signals and the frequency bands used for the HRV analysis were human-specific. The pulmonary artery occlusions used to extrapolate Pcap were performed during ongoing ventilation; the absolute value of Pcap may therefore be positively biased, although this did not change the overall interpretation of the findings in the sensitivity analysis (**Table S2**). The position of the pulmonary artery catheter tip in West zone 3 was not formally verified. Moreover, the PVG so calculated is likely not representative of the whole lung, given the regional heterogeneity of collapse and tidal ventilation and the dorsal-to-ventral vascular and pleural pressure gradients. In addition, a selection bias is possible, as many measurements with atrial extrasystole, affecting HRV calculations, needed to be excluded. Finally, the cohort was heterogeneous and included animals that underwent extracorporeal support. Although we found no significant association between extracorporeal treatment and Pcap, PVG or RMSSD_log_, in a sample of this size this does not exclude a confounding effect.

## Conclusions

In this study we observed that in experimental ARDS and sepsis, an elevation in Pcap independent of PAOP, possibly resulting from pulmonary venoconstriction, may contribute to hydrostatic pulmonary edema even when left ventricular function is normal. Among other concurring factors, the autonomic dysregulation seen in critical illness may be an underappreciated regulator of this process.

## Supporting information

Supplemental methods and results

## Declarations

### Ethics approval and consent to participate

The two experimental protocols from which the present animals derive were approved by the local ethical committee (Niedersächsisches Landesamt für Verbraucherschutz und Lebensmittelsicherheit, LAVES) with the codes 33.9-42502-04-20/3464 and 33.19-42502-04-23/00359. All procedures were performed in accordance with the German Animal Welfare Act and with EU Directive 2010/63/EU, and are reported according to the ARRIVE guidelines. Consent to participate is not applicable to this animal study.

### Consent for publication

Not applicable.

### Availability of data and materials

The datasets generated and analyzed during the current study are available from the corresponding author on reasonable request.

### Authors’ contributions

Mattia Busana: Study conception, analysis, first draft of the manuscript Carlo Chiumiento: Study conception, analysis, first draft of the manuscript Lorenzo Giosa: Study conception, first draft of the manuscript

Lea Klein: Analysis

Simon Schauder: Analysis

Peter Herrmann: Technical support, administrative support

Simone Gattarello: Study conception, technical support, administrative support Onnen Moerer: Supervision

All authors critically revised the manuscript for important intellectual content and read and approved the final manuscript.

## Acknowledgements

We are grateful to all the coworkers who were involved in conducting the animal experiments in our laboratory over the years. Their contribution was essential to the completion of this work. Claude Code assisted in the numerical analysis and in the editing of the manuscript.

