## Supplemental methods and results for "The pulmonary venous pressure gradient in experimental ARDS and sepsis: association with lung edema, tachycardia and autonomic dysfunction"

**Supplemental Digital Content**

### Supplemental methods

#### Induction of ARDS

When ARDS was induced with OA, the acid was injected intravenously in 1 ml aliquots out of a solution obtained by mixing 0.1 ml/kg of pure OA and 20 ml of whole blood. When HCl was used, 50 ml of a 0.1 M HCl solution was repeatedly instilled intratracheally. In both models, the induction was stopped when a PaO_2_/FiO_2_ of 150 mmHg was reached. At baseline, the animals were ventilated in prone position in volume-control mode, a tidal volume of 8 ml/kg, respiratory rate of 15 bpm, inspiratory to expiratory ratio of 1:2, PEEP of 4 cmH_2_O, and a FiO_2_ of 40%. After the ARDS induction the tidal volume was reduced to 6 ml/kg, PEEP increased to 10 cmH_2_O and the FiO_2_ was kept at 40%. The respiratory rate was set to achieve values of PaCO_2_ between 40 and 50 mmHg.

Induction of septic shock

LPS was diluted to obtain a 0.1 mg/ml solution and continuously infused intravenously, targeting the steady state between infusion rate and clinical effect. Septic shock was achieved when both of the following were reached: mean arterial pressure (MAP) below 65 mmHg and arterial blood gas lactate level over 2 mmol/l.

Origin of the study subjects

The ARDS subjects are a subset of the control animals from the Brusatori et al. (1). Following the induction of ARDS, these animals received either minimally invasive CO_2_ removal (ECCO_2_R) or no extracorporeal treatment. As shown in the original publication, such cohorts displayed a very similar level of mixed venous saturations and pulmonary hypertension. The specific methods of the animal preparation can be found in the original publication and related supplement.

The animals in the Controls and Sepsis groups are a subset of a larger ongoing study. This broader investigation is evaluating the impact of a multiorgan support therapy (ADVOS by ADVITOS, Munich, Germany) on metabolic demand during sepsis, and the findings are currently described in a manuscript in preparation. For the sake of clarity, we report the full study protocol below.

##### Animal Preparation

Animals were premedicated with azaperone (2 mg/kg) and ketamine (10 mg/kg) i.m., plus midazolam (4-8 mg), and received amoxicillin trihydrate prophylaxis (16 mg/kg i.m.). Anesthesia was induced with propofol (50-100 mg), sufentanil (100 µg) and pancuronium (0.063 mg/kg) and maintained with continuous infusions of propofol, sufentanil, midazolam, and pancuronium. Animals were intubated and ventilated in the prone position throughout the study (tidal volume 8 ml/kg, respiratory rate ≥15 breaths/min to keep EtCO₂ < 50 mmHg, I:E 1:2, PEEP 5 cmH₂O, FiO₂ 0.40). Euvolemia was maintained with Sterofundin (2 ml/h), thromboprophylaxis with heparin (40-50 IU/kg/h), and blood glucose at 90-120 mg/dL with 40% glucose.

Under ultrasound guidance, animals were instrumented with a central venous catheter, a pulmonary artery catheter, a femoral arterial line and a femoral double-lumen dialysis catheter. A urinary catheter and an esophageal pressure nasogastric tube were also placed. Body weight was monitored continuously. Core temperature (through the pulmonary artery catheter) was kept at 38-39 °C with forced-air warming. After preparation, extracorporeal circulation was started without treatment, and the experimental phase began once temperature reached ≥38 °C.

##### Study timeline

After baseline measurements (no extracorporeal therapy), a 24-h protocol was started. Full measurement sets were collected every 3 h. The Sepsis group comprised animals that underwent extracorporeal therapy for the entire experiment duration (n = 11) and those that did not (they were not connected to the machine). Since the presence of the machine showed no statistical association with the most relevant study variables (Pcap, PVG, RMSSD_log_), these animals were considered a single, homogeneous group.Metabolics (VO_2_, VCO_2_ and related variables) were measured throughout the study with an indirect calorimetry device (Q-NRG+, COSMED). At 24 h, animals were euthanized and necropsied.

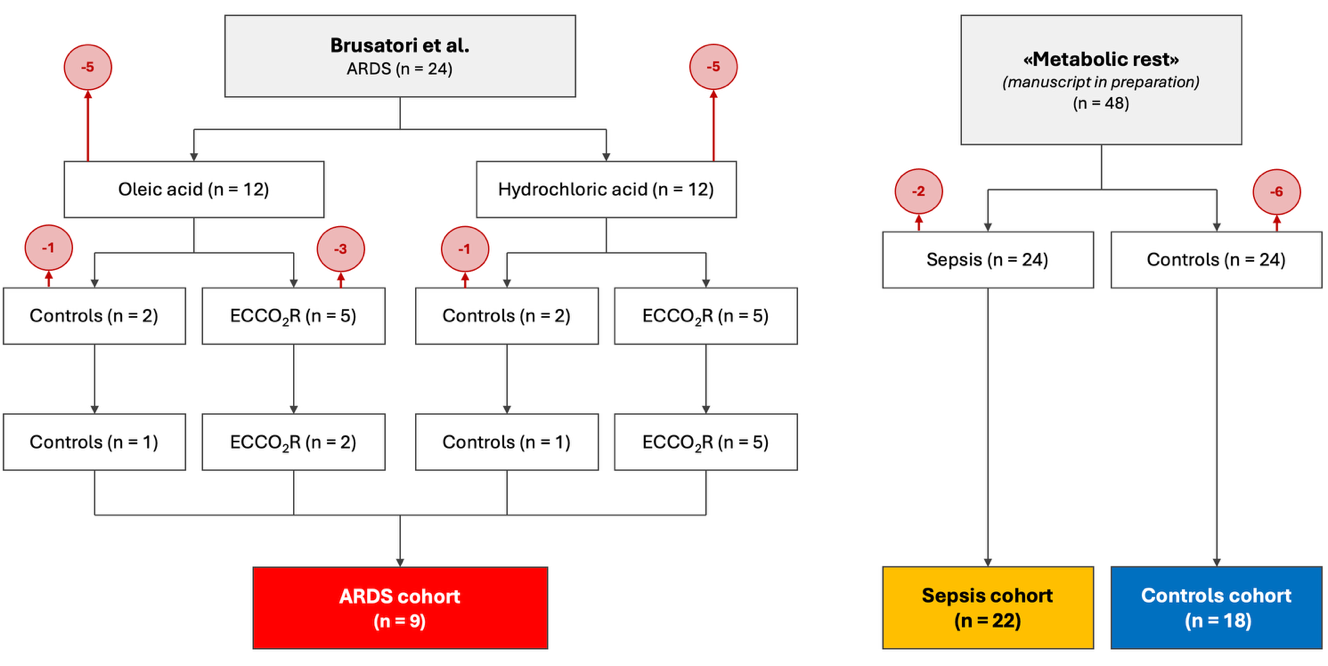

**Figure S1**: Complete inclusion and exclusion counts of the subjects.

##### Hemodynamic management

As maintenance fluids we administered Sterofundin Iso 2 ml/h. Additional doses of crystalloids or colloids (Gelafundin Iso 4%, Braun, Austria) were administered during hemodynamic instability (MAP < 60 mmHg, combined with high dynamic preload Pulse Pressure Variation > 13%, Stroke Volume Variation > 12%). Catecholamine infusion (noradrenaline or adrenaline) was started for hemodynamic instability not responsive to the fluid challenge.

##### Autopsy

At the end of the experiment, the animals were euthanized with a bolus of pentobarbital and the lungs were excised. The blood was allowed to drain freely from the organs, and no intravascular flush was performed.

##### Missing data

The two source protocols had 401 scheduled timepoints in the 49 animals, and 294 (73%) had both a valid Pcap and a valid HRV measurement and were analyzed. Pcap was missing at 63 timepoints (16%): at the time of the experiments, the operators ensured that the PAOP was reliable, not that the pressure decay after occlusion could be used to back-extrapolate Pcap, and occlusions without an analyzable decay were not retained. HRV was missing at 48 timepoints (12%), mostly because of poor signal quality or ectopic beats, and more often late in the experiment and in the injured groups. Both were missing at 4 timepoints.

### Supplemental results

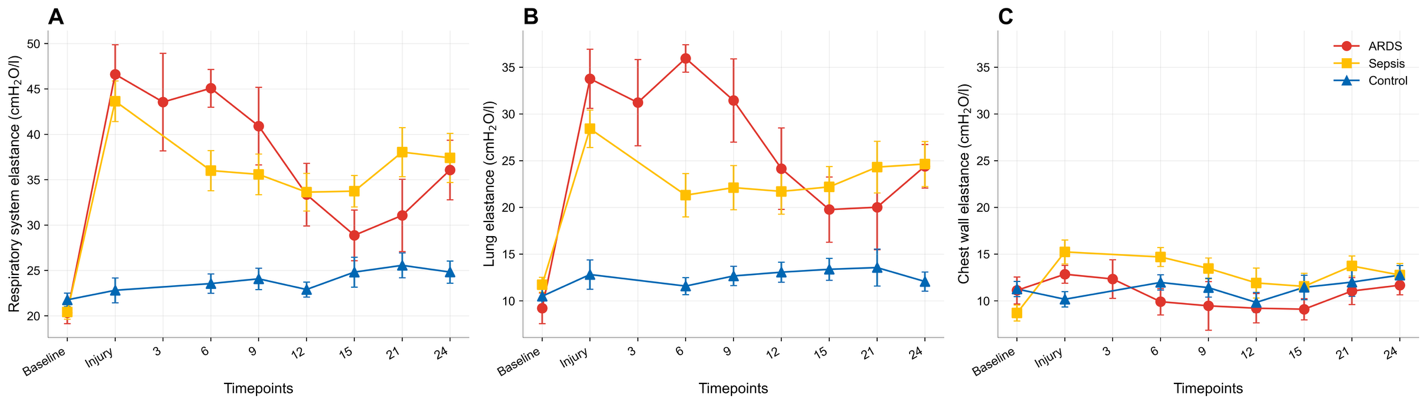

**Figure S2:** Time course of the respiratory system elastance (A) and of its partition into lung elastance (B) and chest wall elastance (C) in ARDS (red circles), Sepsis (yellow squares) and Control (blue triangles) groups.

- Panel A: Respiratory system elastance. Main effects over groups, time and interaction p < 0.001.
- Panel B: Lung elastance. Main effects over groups, time and interaction p < 0.001.
- Panel C: Chest wall elastance. Main effects over groups p = 0.124, time p = 0.008, interaction p = 0.051.

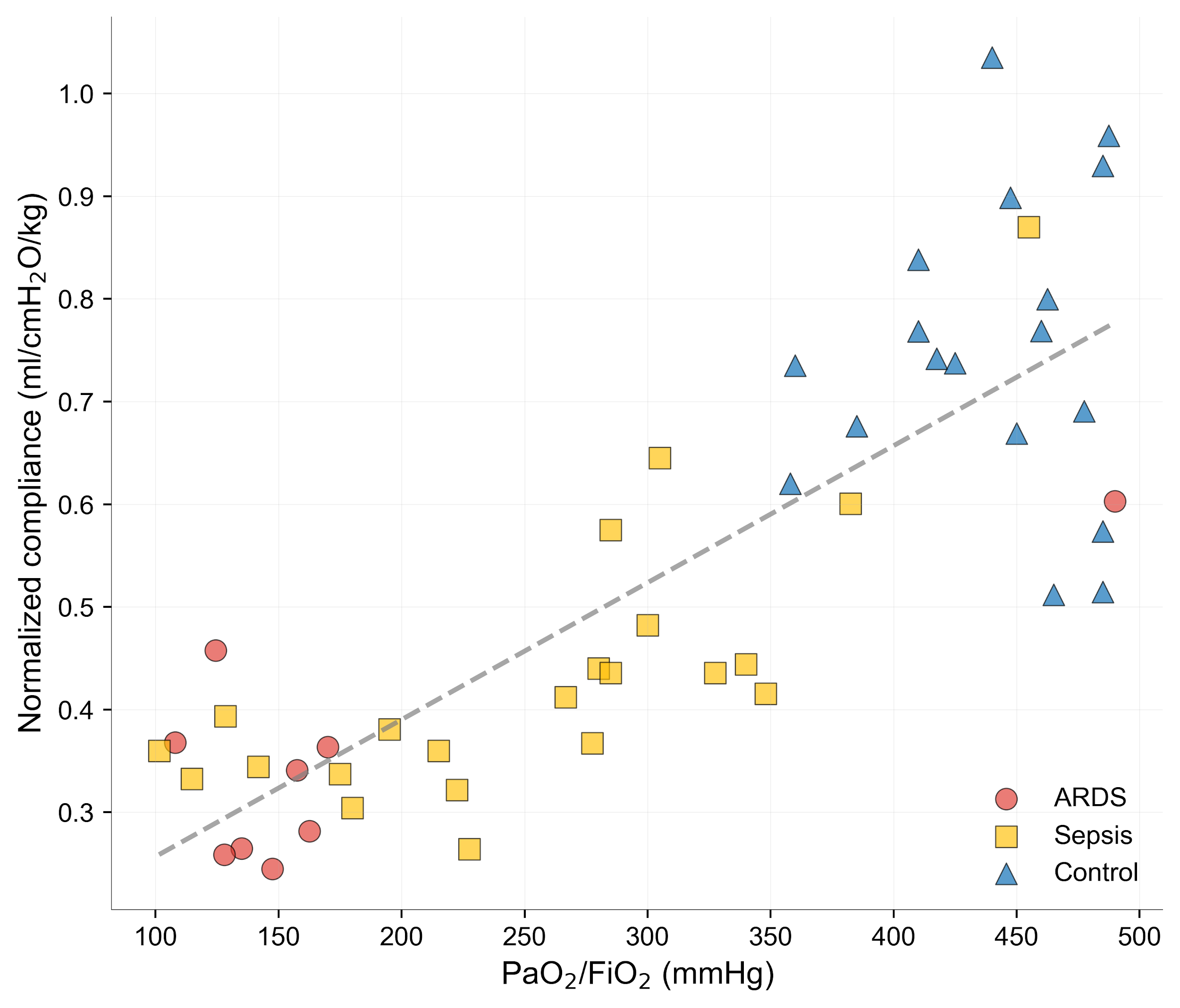

**Figure S3:** Correlation between the lowest normalized compliance value and the lowest PaO_2_/FiO_2_ value we measured during the experiment (Pearson’s r = 0.82, p<0.001).

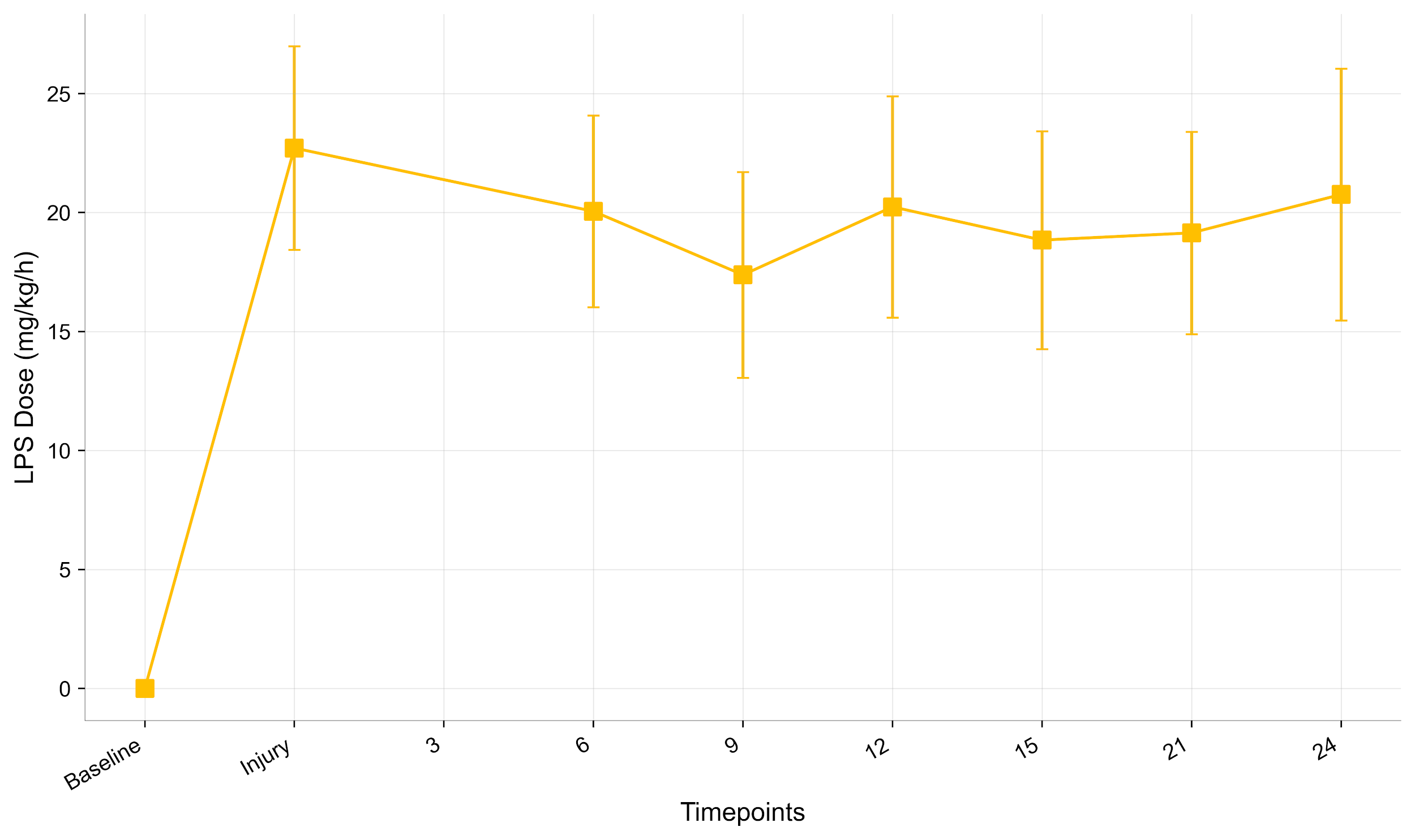

**Figure S4:** Timecourse of the LPS administration in the Sepsis group. As shown, the administration continued along the experiment.

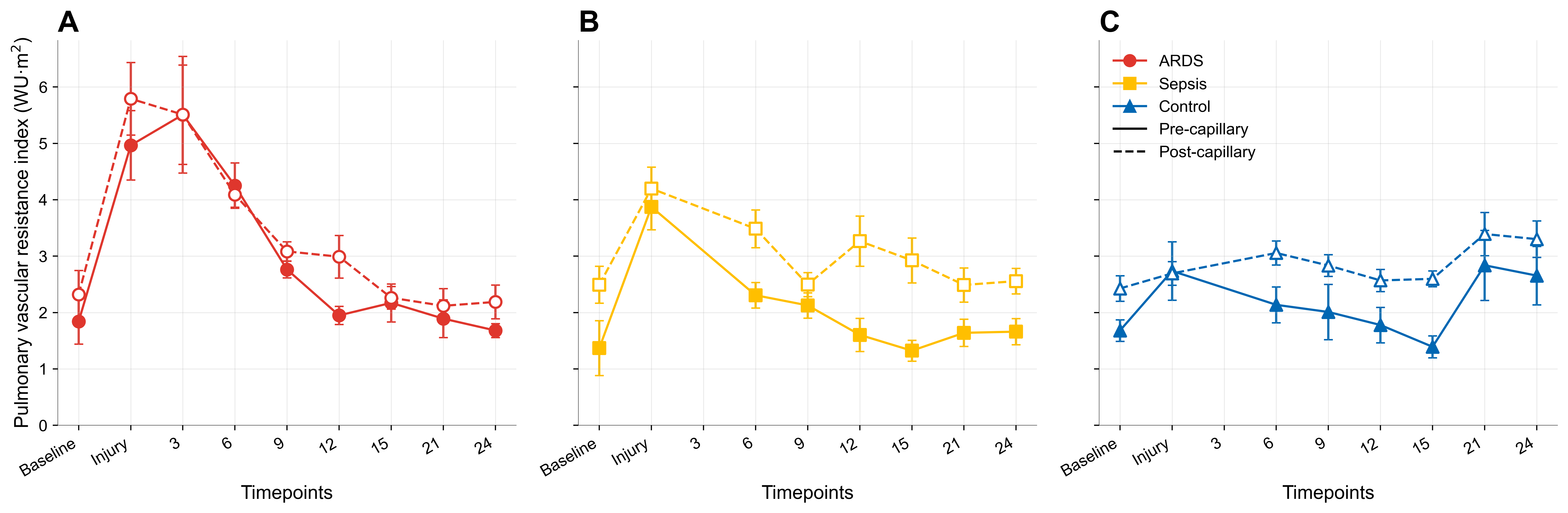

**Figure S5:**

Time course of the pre-capillary (solid lines, filled symbols) and post-capillary (dashed lines, open symbols) pulmonary vascular resistance index (PVRi) in ARDS (red circles, panel A), Sepsis (yellow squares, panel B) and Control (blue triangles, panel C) groups.

Pre-capillary PVRi: main effects over groups p = 0.089, time and interaction p < 0.001. Post-capillary PVRi: main effects over groups p = 0.475, time and interaction p < 0.001.

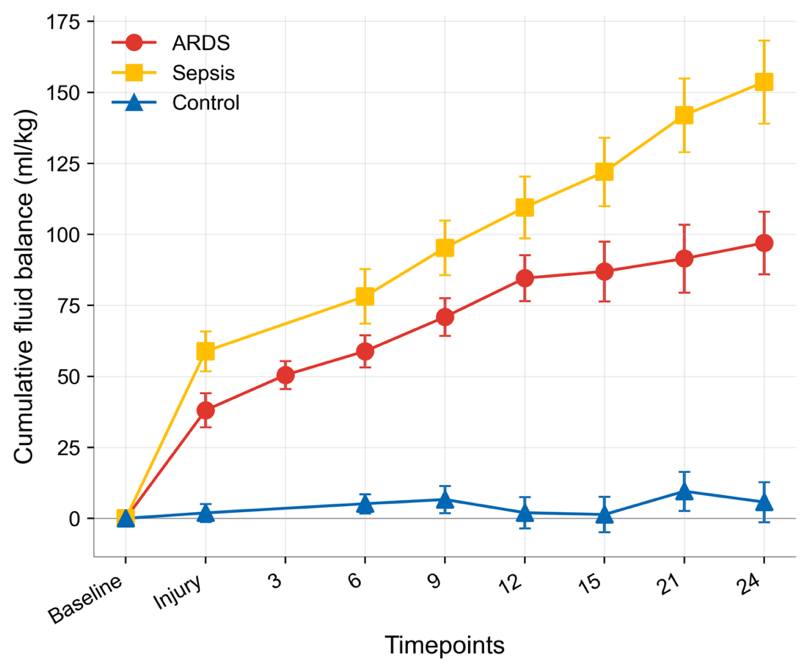

**Figure S6:**

Time course of the cumulative fluid balance in ARDS (red circles), Sepsis (yellow squares) and Control (blue triangles) groups, in ml per kg of body weight at the start of the experiment. At 24 h, the cumulative balance was +97 ml/kg in ARDS, +154 ml/kg in Sepsis, and +6 ml/kg in Control. Main effects over groups, time and interaction p < 0.001.

| **Variable** | **Path a: heart rate → mediator** | **Path b: mediator → PVG, adjusted for heart rate** | **Effect on PVG: total, direct or indirect a × b** | **Proportion mediated** | **Indirect a × b, all mediators together (joint model)** |
| --- | --- | --- | --- | --- | --- |
|  | **Estimate (95% CI), SD units** | **Estimate (95% CI), SD units** | **Estimate (95% CI), SD units unless stated** | **% (95% CI)** | **Estimate (95% CI), SD units** |
| **Total and direct effects** | | | | | |
| Total effect of heart rate on PVG (c) |  |  | **+0.610 (+0.503 to +0.713)** |  |  |
| Total effect of heart rate on PVG, mmHg per 10 beats/min |  |  | **+0.576 (+0.475 to +0.673)** |  |  |
| Direct effect of heart rate (c′), joint model |  |  | **+0.283 (+0.090 to +0.495)** |  |  |
| Sum of the indirect effects, joint model |  |  | **+0.283 (+0.129 to +0.443)** |  |  |
| Proportion mediated, joint model (%) |  |  |  | 50 (23 to 82) |  |
| **Respiratory mechanics** | | | | | |
| Mean airway pressure (cmH₂O) | +0.41 (+0.27 to +0.54) | +0.09 (-0.02 to +0.21) | +0.037 (-0.008 to +0.090) | 6 (-1 to 16) | +0.016 (-0.082 to +0.158) |
| End-expiratory pressure (cmH₂O) | +0.32 (+0.18 to +0.46) | +0.03 (-0.09 to +0.14) | +0.009 (-0.029 to +0.046) | 2 (-4 to 8) | -0.043 (-0.147 to +0.031) |
| **Gas exchange** | | | | | |
| PaO₂/FiO₂ (mmHg) | -0.71 (-0.84 to -0.58) | -0.39 (-0.57 to -0.21) | **+0.272 (+0.143 to +0.417)** | 46 (23 to 74) | **+0.253 (+0.022 to +0.481)** |
| PaCO₂ (mmHg) | +0.48 (+0.37 to +0.63) | +0.31 (+0.17 to +0.43) | **+0.150 (+0.084 to +0.223)** | 26 (14 to 40) | +0.066 (-0.025 to +0.175) |
| **Hemodynamics** | | | | | |
| Cardiac Index (l/min/m²) | +0.12 (-0.03 to +0.29) | +0.07 (-0.01 to +0.18) | +0.009 (-0.003 to +0.033) | 2 (0 to 6) | +0.003 (-0.027 to +0.035) |
| Central venous pressure (mmHg) | -0.05 (-0.25 to +0.14) | +0.00 (-0.10 to +0.09) | +0.000 (-0.014 to +0.011) | 0 (-2 to 2) | +0.003 (-0.016 to +0.019) |
| Mean arterial pressure (mmHg) | -0.48 (-0.62 to -0.32) | +0.01 (-0.10 to +0.11) | -0.004 (-0.052 to +0.051) | -1 (-9 to 8) | -0.010 (-0.054 to +0.049) |
| **Treatment** | | | | | |
| Norepinephrine dose | +0.53 (+0.32 to +0.78) | +0.15 (+0.01 to +0.31) | **+0.079 (+0.004 to +0.146)** | 13 (1 to 25) | +0.050 (-0.021 to +0.096) |
| Cumulative fluid balance (ml) | +0.29 (+0.12 to +0.45) | +0.11 (-0.05 to +0.25) | +0.033 (-0.014 to +0.090) | 5 (-2 to 16) | +0.023 (-0.054 to +0.094) |
| **Metabolic** | | | | | |
| Lactate (mmol/l) | +0.61 (+0.46 to +0.80) | +0.04 (-0.07 to +0.21) | +0.024 (-0.041 to +0.119) | 4 (-7 to 20) | -0.033 (-0.093 to +0.061) |
| Temperature (°C) | +0.36 (+0.17 to +0.57) | -0.13 (-0.22 to -0.02) | **-0.046 (-0.087 to -0.008)** | n.e. (opposite signs) | **-0.043 (-0.076 to -0.008)** |

**Table S1**

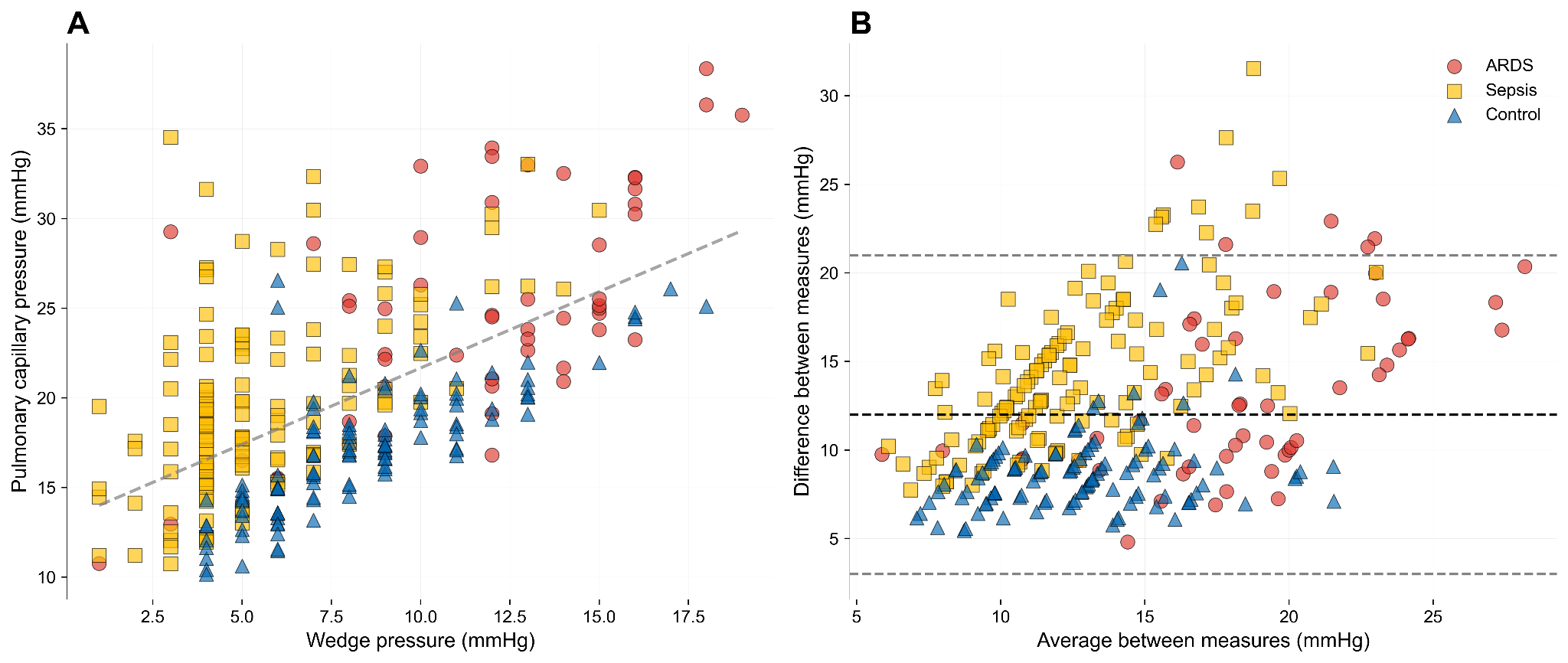

**Figure S7:**

- Panel A: linear correlation between PAOP pressure (x axis) and Pcap (y axis). Pearson’s r = 0.58, p<0.001.
- Panel B: Bland-Altman analysis between PAOP and Pcap: Bias =+12.0 mmHg (Pcap>PAOP), 95% limits of agreement = +3.0 to +21.0 mmHg.

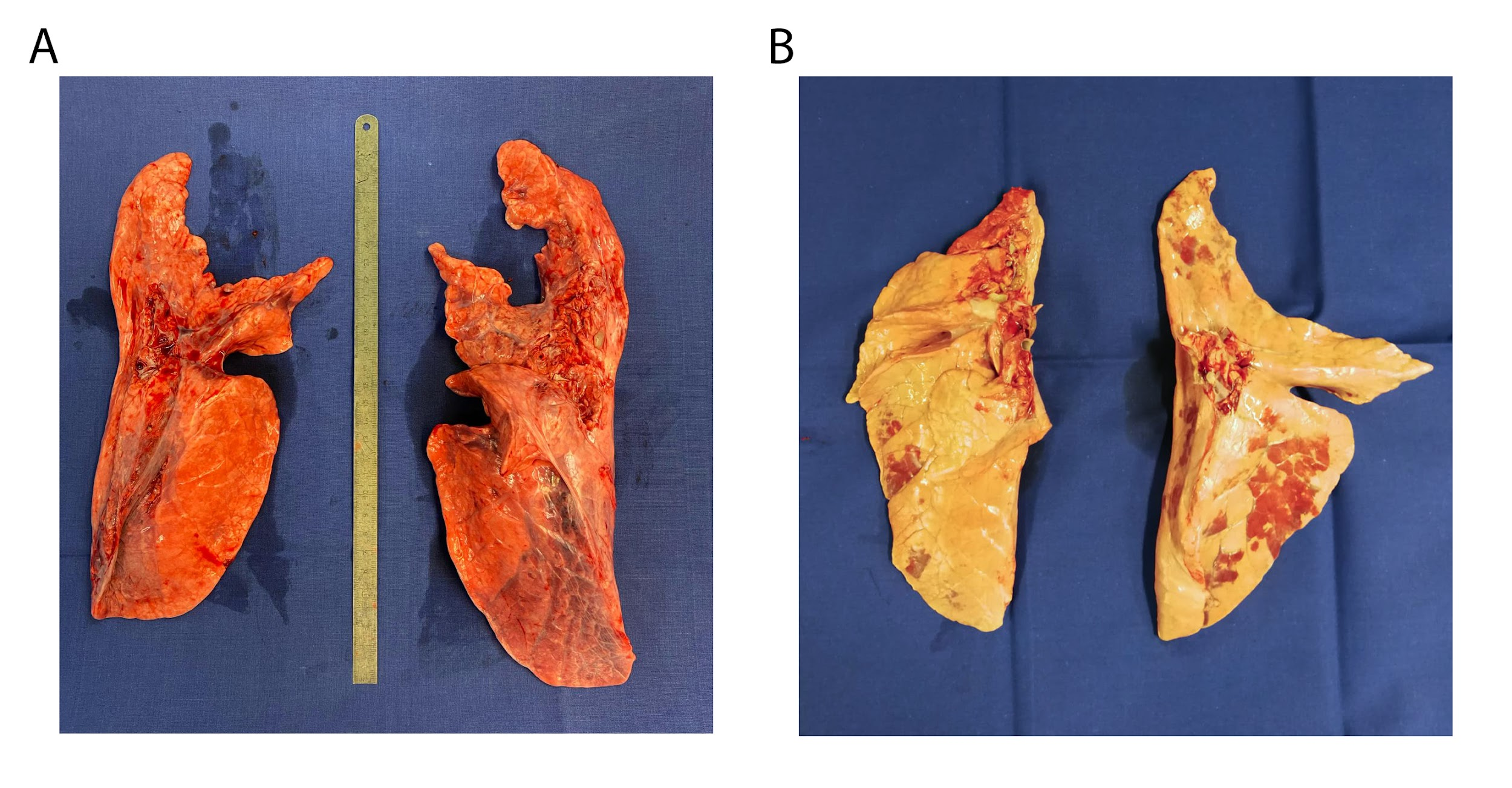

**Figure S8:** Example of lungs excised from the animals belonging to the Control group (panel A) and from untreated animals (panel B) that did not undergo any form of experimental treatment or mechanical ventilation. Macroscopic observation clearly shows that the lungs in panel A are significantly edematous and inflamed. In contrast, the lungs in panel B exhibit only patch atelectasis, which is a result of the harvesting process.

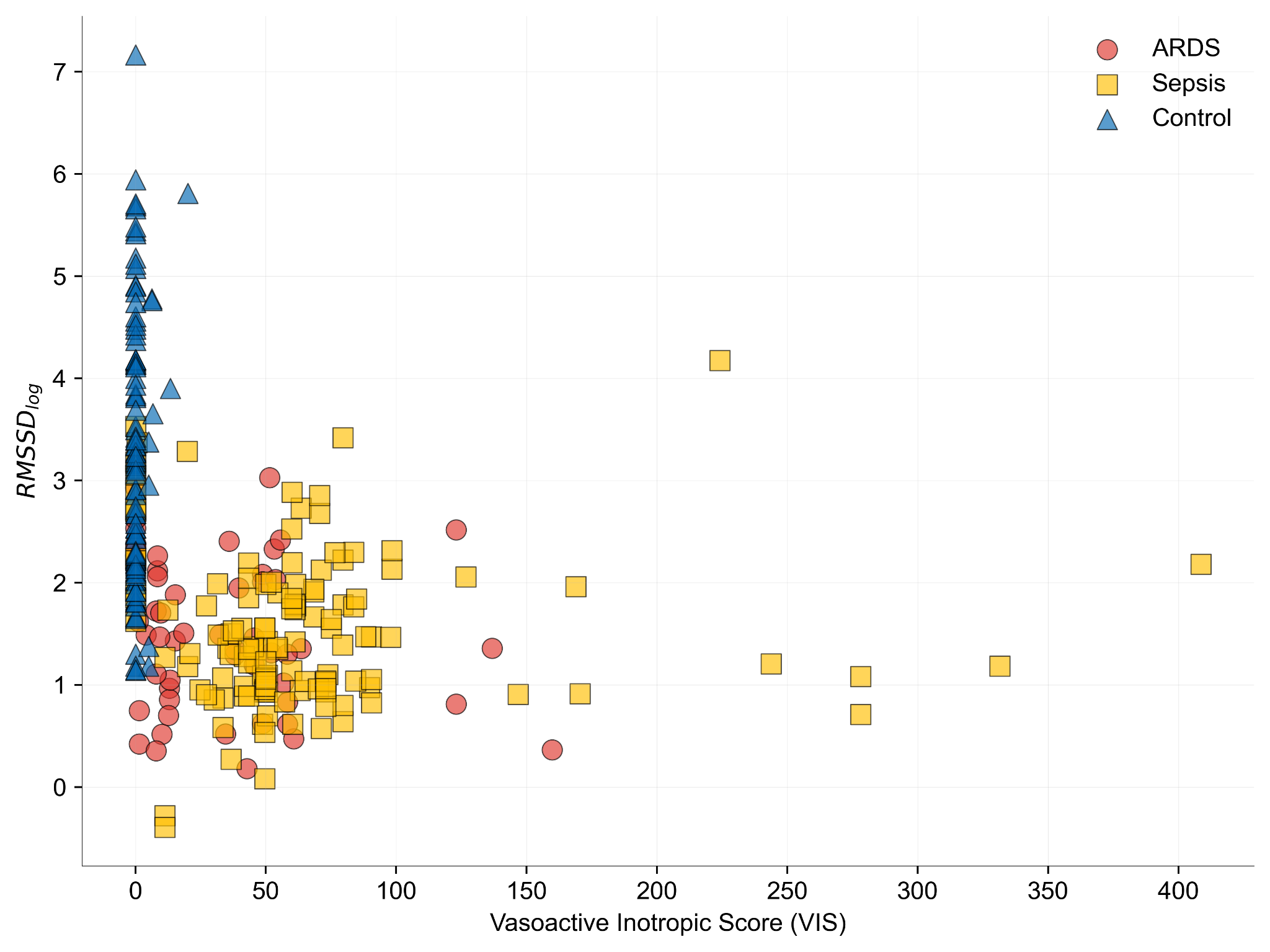

**Figure S9:** relationship between the Vasoactive Inotropic Score (x axis) and the RMSSD_log_

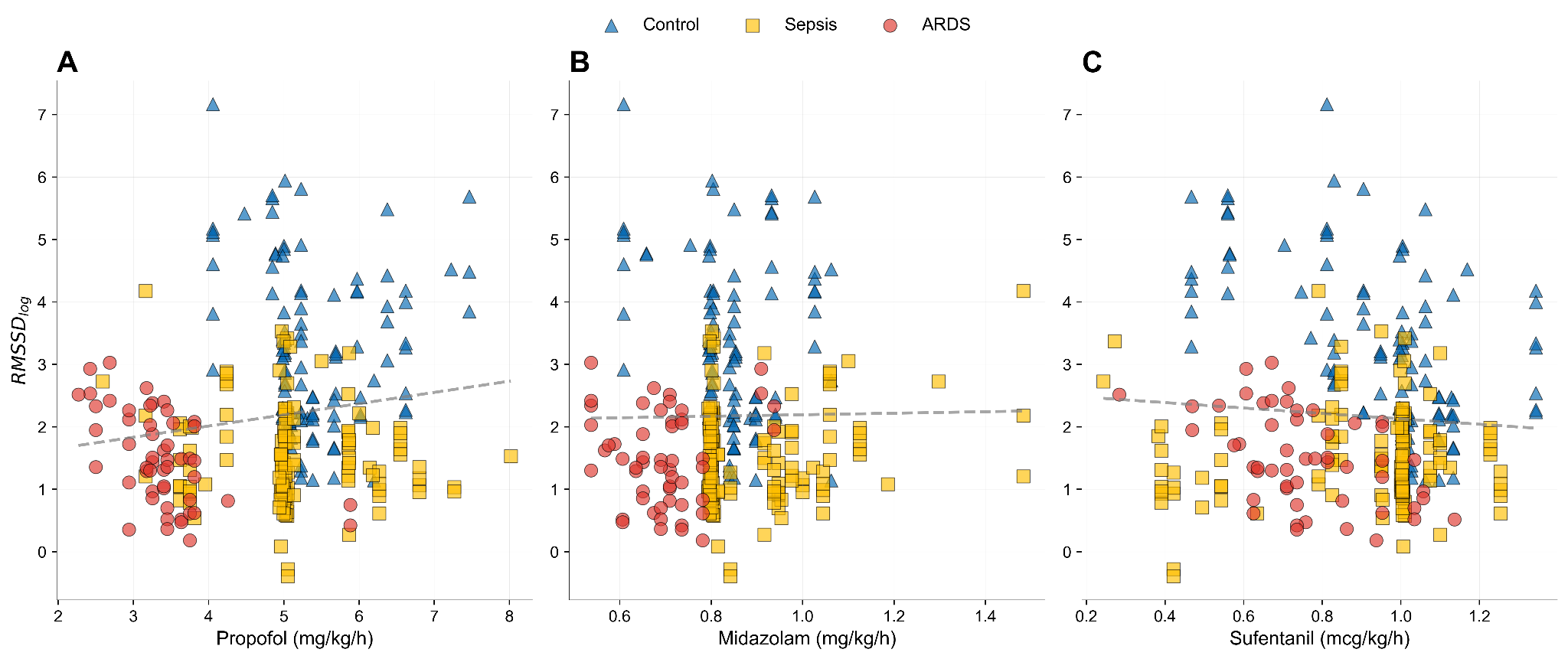

**Figure S10:** relationship between RMSSDlog (y axis) and the administration of propofol (panel A), midazolam (panel B) and sufentanil (panel C).

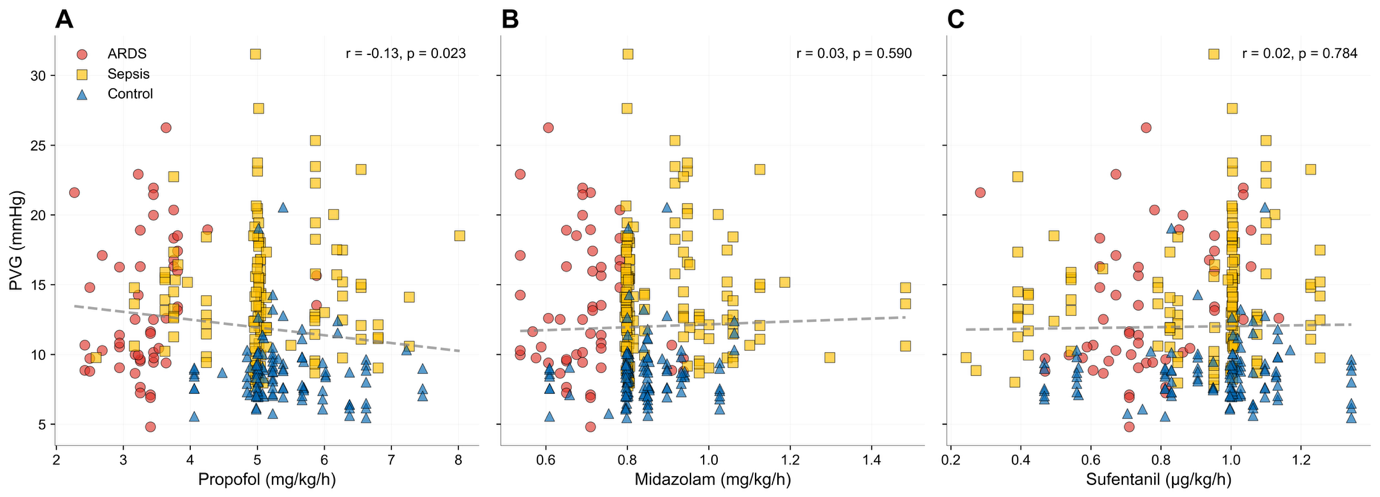

**Figure S11:** relationship between PVG (y axis) and the administration of propofol (panel A), midazolam (panel B) and sufentanil (panel C).

| **Assumed overestimation of Pcap** | **Fraction of PVR_ipost_ at Baseline** | **Change in PVG from Baseline to Injury, mmHg (95% CI)** | | |
| --- | --- | --- | --- | --- |
|  | **%** | **ARDS** | **Sepsis** | **Control** |
| None (as measured) | 54–66 | +8.2 (4.0 to 12.4) | +7.9 (3.5 to 12.2) | −0.6 (−3.5 to 2.3) |
| Constant, 3 mmHg | 33–43 | +8.2 (4.0 to 12.4) | +7.9 (3.5 to 12.2) | −0.6 (−3.5 to 2.3) |
| Constant, 5 mmHg | 17–28 | +8.2 (4.0 to 12.4) | +7.9 (3.5 to 12.2) | −0.6 (−3.5 to 2.3) |
| Constant, 7 mmHg | 1–13 | +8.2 (4.0 to 12.4) | +7.9 (3.5 to 12.2) | −0.6 (−3.5 to 2.3) |
| Proportional, 20% | 34–46 | +5.7 (2.3 to 9.1) | +4.5 (0.3 to 8.6) | −0.9 (−4.1 to 2.2) |
| Proportional, 30% | 24–36 | +4.5 (1.3 to 7.6) | +2.8 (−1.3 to 6.9) | −1.1 (−4.4 to 2.2) |
| Proportional, 40% | 14–26 | +3.2 (0.1 to 6.4) | +1.1 (−2.9 to 5.1) | −1.3 (−4.8 to 2.3) |

**Table S2**: Sensitivity analysis: the back-extrapolation of the pressure decay after occlusion, performed without an expiratory pause, may overestimate Pcap. At Baseline, 54–66% of the pulmonary pressure drop was located downstream of the capillaries, compared with 20–40% reported in the literature. Each row subtracts from every Pcap measurement either a constant amount (mmHg) or an amount proportional to the pulmonary pressure drop of that measurement. The proportional scenario approximates an error that grows with vascular resistance. A constant overestimation does not alter the changes in PVG or the correlations, whereas a proportional one attenuates them progressively.
